# VevoTEC: A tool for Visualizing the evolutionary Transformation of Ecological Communities

**DOI:** 10.64898/2026.12.27.776966

**Authors:** Jacob H. Riina, Claudia Bank, Suman G. Das

## Abstract

The fitness effect of a mutation depends not only on the genotypic background in which it occurs, but also on the composition of the population in which the de novo mutant arises. Present work on fitness landscapes is beginning to address this fact, but tools for systematically representing the topology of such eco-evolutionary landscapes is lacking. To address this, we conceptualize ‘set transition graphs’ that represent the effect of de novo mutations on genetically polymorphic or multi-species communities, and introduce a new tool called VevoTEC, available as an R shiny app, that plots these graphs based on user input and highlights their key features.

## 2 Introduction

The interactions between different variants or species within a community are traditionally studied in ecology, whereas the effects of genetic interactions on individual fitness and their consequences usually belong to the domain of evolutionary biology. However, it is increasingly recognized that these two domains affect each other and can thus benefit from integrated approaches. In particular, eco-evolutionary processes may be seen as population dynamics unfolding over discrete and structured genotype spaces [Srivastava et al., 2026]. However, the theory of fitness landscapes, which maps genotypic sequences to fitness, usually assumes a static fitness value independent of population composition. Consequently, the landscape topology can be described by a so-called *fitness graph* Crona et al. [2013], a directed graph whose nodes are individual genotypes and whose edges point toward higher-fitness mutants. This description becomes inadequate when a global ranking of genotypes by fitness is impossible, for example when multiple variants or species exhibit ecologically stable coexistence, or when fitness depends on population structure. We propose a generalization of the fitness graph concept and present a new visualization tool allowing for representation of genetically polymorphic populations as graph nodes. The visualization tool is available as a R shiny app [Chang et al., 2025] and automates the plotting of these landscapes in the form of chord diagrams [Krzywinski et al., 2009]. It also computes and highlights the key topological features of the landscapes.

## 3 Plotting with VevoTEC

To represent genetically composite communities as ingredients of a fitness landscape, we generalize a fitness graph to a *set transition graph* and plot it as a chord diagram. Each node of the set transition graph is a set of stably coexisting genotypes in a population. Genotypes may belong to different species or genetic variants within the same species, and are represented as binary strings of a fixed length, with any binary alphabet allowed in the plot. A directed edge connecting a source to a target node indicates that a mutation in one of the source node’s genotypes can transform the population into the set of genotypes represented by the target node. For example, a *de novo* mutant may establish to stably coexist with the source population, displace one or more of the genotypes in the source population, or possibly go extinct while simultaneously causing the extinction of other genotypes in the source population. Directed edges connecting the sources to the targets capture all such transitions effected by *de novo* mutations.

Two types of plots can be generated with the package.

### 3A Single-species graph with variable degree of polymorphism

A node consists of either one or multiple genotypes and represents the variants present in a population of a single species. Each node can be monomorphic (one variant), dimorphic (two variants), trimorphic (three variants), etc. Nodes with different degrees of polymorphism are grouped separately and marked with distinct colors. The transitions between nodes are provided by the user as an adjacency matrix.

#### Application example

To illustrate this type of plot, we utilize the NKp fitness landscape model [Barnett, 1998], where each genotype consists of *N* loci, each having *K* partners with which it epistatically interacts. Parameter *p* controls the frequency of neutral mutations in the landscape. We generated an instance of this model with *N* = 3, *K* = 1, *p* = 0.5. (See Supplementary Materials for the fitness table.) Every genotype is represented as a monomorphic node, and further, for illustration, we use neutrality as a simple proxy for coexistence: any two genotypes with identical fitness are grouped into a dimorphic node. A directed edge from a monomorphic node *g*_1_ to another monomorphic node *g*_2_ exists if *g*_1_ and *g*_2_ differ by a single mutation and *g*_2_ is fitter than *g*_1_; for example, the edge from 000 to 100 in Figure 1a exists because the latter arises from mutation at the first locus of 000 and fixes in the population since it is fitter. An edge from a monomorphic node *g*_1_ to a dimorphic node comprising *g*_1_, *g*_2_ exists if *g*_2_ results from a single neutral mutation occurring in *g*_1_; for example, in Figure 1a, a neutral mutation at the third locus of 111 produces 110, which then coexists with it, as represented by a dimorphic node. An edge from a dimorphic to a monomorphic node exists when one of the two genotypes gives rise to a single mutant that is fitter than both genotypes in the dimorphic node. For example, consider the dimorphic node in Figure 1a comprising 110 and 111. A mutation at the first locus of 110 produces 010, which is fitter and therefore displaces both 110 and 111, as shown by the directed edge to the monomorphic node 010.

**Figure 1.**
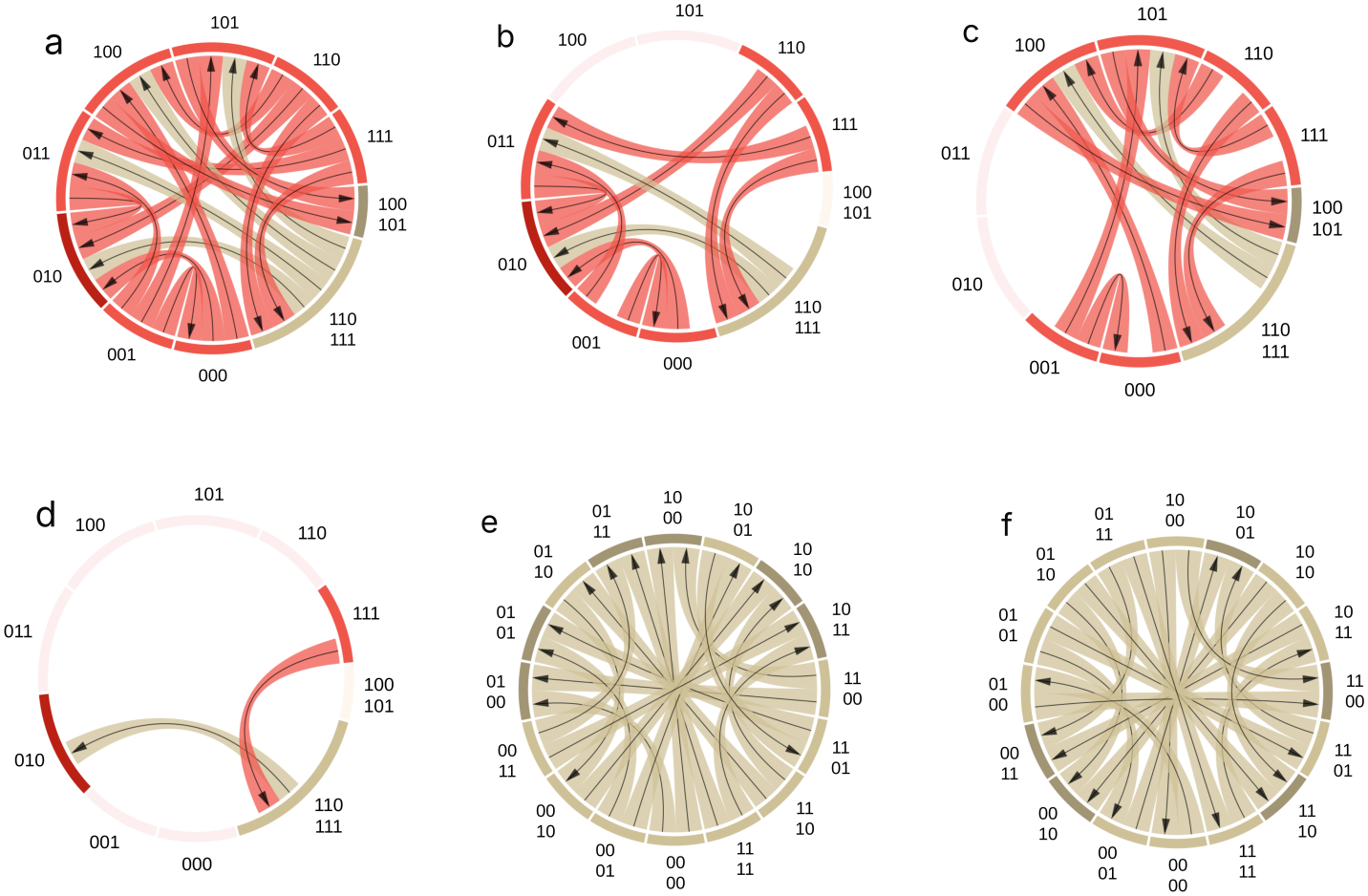
All panels have been adapted from the output of the VevoTEC package. **a.** A single-species fitness landscape with genetically monomorphic and dimorphic population states based on fitnesses using the NKp model. **b-c**. The nodes and edges in the adaptive basins of the monomorphic and dimorphic peaks, respectively, of the system in Figure 1a. **d**. The shortest distance path from 111 to the peak 010 in the landscape of Figure 1a. **e-f**. The landscapes of the first and second species, respectively, of the coupled landscape in an instance of the NKC model. In e, the first species label is on top, and in f, the second species label is on top.

#### Adaptive basins

A node belongs to the *adaptive basin* of a peak if there exists a series of directed edges from the node to that peak. The user can choose one or more peaks and selectively display all nodes in their adaptive basins and all edges within those basins. This is available for both the single-species and multi-species plotting options. The adaptive basin of the monomorphic peak 010 is shown in Figure 1b, and that of the dimorphic peak comprising 100 and 101 in Figure 1c.

#### Shortest paths

A mutational path (or simply, a path) is a series of directed edges from a node to a peak. The user can display the shortest path(s) (i.e., paths with the fewest edges) between a chosen genotype and a peak. The application computes the shortest path(s) from the input data and displays the corresponding directed edges. When multiple shortest paths exist, all are computed, and one or more of the paths can be chosen to be displayed. If there is no path from the chosen genotype to the peak, the user is alerted. The shortest path from 111 to 010, comprising two edges, is shown in Figure 1d.

### 3B Multi-species graph based on coupled fitness landscapes

Each node contains the same number of genotypes, and each genotype in the node can belong to a distinct species within the community. Every genotype in every node has a fitness specific to that genotype-node combination. This plotting option can be used, for example, in a two-species fitness landscape, where the fitness of a genotype in species 1 depends on the genotype in species 2 present in the community.

#### Application example

We use an example from [Hablützel et al., 2026] using the NKC model [Kauffman and Johnsen, 1991] to illustrate this. The model describes two species, each with genotypes of *N* loci and *K* epistatic interaction partners of each locus. Each locus in each species interacts with *C* loci of the genotype of the other species. This produces a coupled two-species fitness landscape, in which the fitness of a species depends on the partner species’ genotype. Figure 1e shows the graph of the first species and Figure 1f shows the graph of the second species in a two-species landscape generated with *N* = 2, *K* = 1, *C* = 1 [Hablützel et al., 2026]. (See Supplementary Materials for the fitness tables.) Each graph shows fitness-increasing transitions in a species caused by mutations in this species’ genotype. The direction of the transitions depends on the partner species’ genotype. For example, the first species transitions from 00 *→* 01 when the partner species genotype is 00, but the transition is in the opposite direction when the partner genotype is 10. For each species, peak genotypes (conditional on the partner genotype staying fixed) are shown in darker color. A peak in the coupled landscape occurs where the same pair of genotypes is a peak in both graphs, such as the pair comprising 10 (first species) and 00 (second species) in the example. The options for plotting adaptive basins and shortest paths discussed in the single-species subsection are available for the multi-species graph as well (not shown in the figures).

## 4 Methods

The app can plot two types of diagrams. The first corresponds to a polymorphic single-species landscape and the second to a multi-species landscape. In each case, the genotypes must be binary sequences of fixed length.

### Data input and processing

Input data may be uploaded in either of two formats: as a fitness table or as an adjacency matrix. The fitness table takes the form of a CSV file with a header row: “Species 1”, “Species 2”, “Fitness”, where the first two columns are genotypes of distinct species in the system, given as a binary vector of any two alphanumeric symbols, and the final column is a positive numeric value representing the fitness of Species 1, the determination of which is left to the user. Upon upload of this data file, the app calculates an adjacency matrix representing all possible fitness-increasing transitions between states described in the table. This type of data object is also directly parseable by the app, and a file containing a tab-separated transition matrix with a header row corresponding to all states in the system can alternatively be provided as input. Finally, depending on user input, the app will attempt to order all states by increasing distance from the wild type, i.e the shortest mutational path starting from the zero genotype that includes all genotypes in a state. If the state is monomorphic, this is simply the Hamming distance between zero and the genotype of interest. If the state is polymorphic, we calculate the path length of a *k −* min span tree over a Hamming space with dimension equal to the bit width of genotypes in the dataset. This is accomplished for dimorphic nodes by evaluating the Hamming distance of both genotypes from zero, selecting the shorter, and adding the remaining Hamming distance between the two.

### Visualizing adaptive basins

We provide a widget in the app sidebar that allows the user to select any combination of fitness peaks on the landscape and highlight all populations for which there exists a mutational path to those peaks. VevoTEC calculates these basins through a breadth-first search algorithm using the ‘bfs’ function from the igraph packageCsárdi and Nepusz [2006], following fitness-decreasing paths starting from each peak.

### Visualizing shortest mutational paths

We provide a widget allowing the user to select any community within the system and identify the shortest mutational path or paths to a chosen fitness peak. If this is not possible, a message “No possible paths” is returned. The existence and identities of these paths are calculated using the ‘all_shortest_paths’ function from the igraph package.

## 5 Data availability

The contents of the app, as well as example datasets, are available at https://github.com/banklab/VevoTEC and will be archived on Zenodo upon publication of the paper.

